# *In vitro* Time-resolved FRET-based Quantitative Profiling of Candidate KAI2 Ligands

**DOI:** 10.64898/2026.12.10.773096

**Authors:** Kotaro Nishiyama, Yutaro Harada, Taiki Suzuki, Jun Takeuchi, Rui Sun, Kengo Hayashi, Kiyoshi Mashiguchi, Kohki Akiyama, Shinjiro Yamaguchi, Yoshiya Seto

## Abstract

*KAI2/D14L/HTL*, a member of the α/β-fold hydrolase superfamily, is a closely related paralog of the strigolactone (SL) receptor, DWARF14 (D14). KAI2 is involved in developmental processes, stress responses, and symbiosis with arbuscular mycorrhizal fungi. Although KAI2 is involved in the perception of smoke-derived germination stimulants called KARRIKINs (KARs), the identity of its proposed endogenous ligand, termed the KAI2 ligand (KL), remains unknown. Assays such as yeast two-hybrid and pull-down assays have been used to evaluate chemicals that modulate KAI2 signaling by monitoring interactions between KAI2 and its signaling partner proteins. However, the binding affinities of these chemicals and their agonistic and antagonistic activities toward KAI2 have not been systematically and quantitatively evaluated. Here, we developed a time-resolved Förster resonance energy transfer (TR-FRET)-based method for the *in vitro* evaluation of candidate KAI2 agonists. This TR-FRET method enables quantitative, high-throughput, and kinetic measurements of the agonist-induced interaction between Arabidopsis KAI2 and SMAX1, a key repressor of KAI2 signaling, without cellular metabolic conversion of the test compounds. Using this method, we quantitatively evaluated the agonistic activities of previously reported synthetic KAI2 ligands and found that desmethyl-type germinone is a potent agonist that induces the KAI2–SMAX1 interaction with an EC_50_ value in the nanomolar range. In contrast, naturally occurring compounds previously proposed as KAI2 ligands, including KARs, sesquiterpene lactones (STLs), and the flavonoid daidzin, failed to induce this interaction. Our assay provides a platform for characterizing the intrinsic activity of KAI2 agonists and investigating the molecular mechanisms underlying KL perception by KAI2.

**Significance statement:** Here, we developed a time-resolved FRET-based *in vitro* assay that enables quantitative, high-throughput, and kinetic evaluation of the agonistic activities of compounds toward the KAI2 receptor, and applied this method to systematically assess synthetic and naturally occurring compounds associated with KAI2 signaling. Our assay provides a powerful platform for characterizing the intrinsic activities of candidate KAI2 agonists and investigating the molecular mechanisms underlying KL perception by KAI2.

## Introduction

Phytohormones are physiologically active substances that dynamically regulate plant development, growth, and immunity. In addition to their endogenous functions, strigolactones (SLs), a class of phytohormones involved in shoot branching inhibition (Umehara *et al*., 2008; Gomez-Roldan *et al*., 2008), are secreted into the rhizosphere and serve as biological communication signals affecting surrounding plants and microorganisms (Cook *et al*., 1966; Akiyama *et al*., 2005). Moreover, there have been some reports that rhizosphere metabolites modulate phytohormone signaling pathways agonistically or antagonistically through physical binding to phytohormone receptors such as the auxin receptor TRANSPORT INHIBITOR RESPONSE 1 (TIR1) (Ortiz-Castro *et al*., 2011; Yin *et al*., 2022), the SL receptor DWARF14 (D14) (Zhang *et al*., 2025), and the D14 paralog KARRIKIN INSENSITIVE 2/DWARF14-Like/HYPOSENSITIVE TO LIGHT (KAI2/D14L/HTL) (Han *et al*., 2024; Sun *et al*., 2026).

*KAI2/D14L/HTL* is involved in developmental processes and stress responses such as germination, hypocotyl elongation, drought tolerance, and symbiosis with arbuscular mycorrhizal fungi (Sun and Ni, 2011; Waters *et al*., 2012; Li *et al*., 2017; Wang *et al*., 2018; Choi *et al*., 2020). Although the KAI2 receptor perceives smoke-derived compounds called KARRIKINs (KARs) (Waters *et al*., 2012; Guo *et al*., 2013), the endogenous KAI2 ligand (KL), proposed as a novel plant hormone, remains unidentified (Conn and Nelson, 2015). Given that KL is unidentified, chemical genetic approaches using synthetic ligands are powerful tools to elucidate the KAI2 signaling pathway. The most widely used synthetic KAI2 agonist, (–)-GR24, has a methylbutenolide (commonly known as the D-ring) connected via an enol ether bond, and is hydrolyzed by KAI2, which belongs to the α,β-hydrolase family (Scaffidi *et al*., 2014). Furthermore, since GR24 analogues with demethylated butenolide moieties exhibit higher activity, it appears that a smaller skeleton than methylbutenolide fits the active site of KAI2 (Yao *et al*., 2021). In addition, germinone (Ger), in which biphenyl and methylbutenolide are connected via an ether bond, has been developed as a weakly hydrolysable KAI2 agonist, yet it also acts on D14 (Fukui *et al*., 2019). Our group has further developed a desmethyl-type Ger (dMGer) that acts potently and specifically on the KAI2 receptors (Okabe *et al*., 2023). Various natural and synthetic KAI2 ligands and their candidate compounds have been reported. However, there has been a lack of systematic and quantitative evaluation not only of their binding affinities but also of their KAI2-activating or -inhibiting abilities. D14/KAI2 receptors are activated upon perceiving an agonist and subsequently interact with the F-box protein, MORE AXILLARY GROWTH2 (MAX2), which is a component of a Skp1-Cullin-F-box (SCF)-type E3 ubiquitin ligase complex (Hamiaux *et al*., 2012; Yao *et al*., 2016; Tanaka *et al*., 2026). This ubiquitin ligase machinery recognizes and ubiquitinates the transcriptional repressors, SUPPRESSOR OF MAX2 1 (SMAX1) and SMAX1-likes (SMXLs), leading to their degradation and thereby inducing the downstream signaling pathway (Jiang *et al*., 2013; Zhou *et al*., 2013; Wang *et al*., 2020; Khosla *et al*., 2020). As KAI2 agonists trigger such protein-protein interactions (PPIs), analytical methods for analyzing PPIs provide insights into the mode of ligand action toward the receptors. So far, the PPIs between KAI2 and its signaling partners have been evaluated by yeast two-hybrid (Y2H), split reporter complementation, and co-immunoprecipitation/pull-down assays. However, these methods have limitations such as insufficient quantitative accuracy. Moreover, we should consider the possibility of the cellular metabolism of the test compound during the assay (Toh *et al*., 2014; Khosla *et al*., 2020; Wang *et al*., 2020; Tanaka *et al*., 2026). In our previous study, we established an *in vitro* time-resolved Förster resonance energy transfer (TR-FRET) analytical method for monitoring the SL-triggered interaction between Arabidopsis D14 (AtD14) and its partner proteins MAX2 or SMXL7, as well as between *Orobanche minor* divergent clade KAI2 (OmKAI2d) and OmSMAX1 (Suzuki, Nishiyama, *et al*., 2025). The TR-FRET method is an experimental technique to detect PPIs based on energy transfer between luminescent lanthanide metal complexes and general fluorescent dyes enabling time-course monitoring the PPIs in a quantitative, robust, and high-throughput manner. Indeed, the OmKAI2d–OmSMAX1-based TR-FRET assays provided valuable insights into the intrinsic activity of candidate receptor agonists (Suzuki, Ishikawa, *et al*., 2025). Here, we developed an *in vitro* TR-FRET assay system for analyzing the Arabidopsis KAI2–SMAX1 interactions. The activities of various synthetic and naturally occurring candidate KAI2 ligands were quantitatively and kinetically evaluated by TR-FRET, offering insights into the functions of KAI2 ligands independent of metabolic effects.

## Results and Discussion

### Development of the TR-FRET assay system to detect KAI2–SMAX1 interactions

We have previously optimized the types and positions of TR-FRET acceptors fused to the SL receptors, D14 and KAI2d, using the terbium (Tb) cryptate complex as the donor attached to the partner proteins (Suzuki, Nishiyama, *et al*., 2025). Briefly, the receptors with C-terminal mEGFP were superior to other constructs. Given that D14/KAI2d and KAI2 share similarity in their ability to form the E3 ligase machinery, we prepared Arabidopsis KAI2 protein fused to mEGFP at the C-terminus (AtKAI2-mEGFP). In addition, we also performed expression and purification of 3×FLAG-tagged Arabidopsis SMAX1 (3×FLAG-AtSMAX1), which can be post-labeled by the Tb cryptate-modified anti-FLAG antibodies, according to the previously reported procedure (Khosla *et al*., 2020; Suzuki, Nishiyama, *et al*., 2025). Upon KAI2 agonist treatment, AtKAI2-mEGFP can interact with 3×FLAG-AtSMAX1, thereby bringing the fluorophores into proximity and resulting in FRET (Figure 1A). The results of CBB staining and western blotting clearly indicated that we successfully obtained 3×FLAG-AtSMAX1 as the main product (Figure S1A). To confirm the activity of the purified AtSMAX1, a pull-down assay was performed by using AtKAI2-mEGFP-immobilized GFP nanobody beads (Figure S1B). The detected band intensity of 3×FLAG-AtSMAX1 was enhanced in the presence of a racemic mixture of dMGer (*rac*-dMGer), indicating that the prepared recombinant proteins maintained the PPI activity. In TR-FRET analyses using these purified protein samples, we measured time-gated fluorescence intensities around 520 and 485 nm, corresponding to the acceptor mEGFP and the donor Tb cryptate, respectively, and subsequently calculated “TR-FRET signal” as a ratio of the fluorescence intensity of the acceptor to that of the donor (Figure S2). Figure 1B shows the TR-FRET signals in the presence of 5 μM *rac*-dMGer, normalized by the buffer control signals, after incubation for 180 min. These results clearly showed that the signals increased upon the addition of *rac*-dMGer in an AtKAI2- and AtSMAX1-dependent manner, strongly suggesting that the agonist-triggered PPI induction was successfully detected by the TR-FRET assay. For instance, when the concentrations of AtKAI2 and AtSMAX1 were 10 nM and 1 μg/mL, respectively, the signals increased three-fold upon the addition of *rac*-dMGer. To further investigate the optimal conditions, AtSMAX1 titration experiments were performed in the absence and presence of *rac*-dMGer at a fixed AtKAI2 concentration of 10 nM. The TR-FRET signal gradually increased as AtSMAX1 concentrations increased up to 5 μg/mL (Figure 1C). Based on these results, we performed subsequent assays using 10 nM AtKAI2 and 1 or 5 μg/mL AtSMAX1, which provided superior signal-to-background ratios. Next, we carried out TR-FRET measurements using a Ser95-to-Ala mutant of AtKAI2 fused with mEGFP (AtKAI2^S95A^-mEGFP) which lacks both the catalytic and signal-transducing functions (Waters *et al*., 2015). In the case of AtKAI2^S95A^-mEGFP, treatment with dMGer produced no TR-FRET signal increase, supporting the capability of TR-FRET assays to specifically detect agonist activity (Figure 1D). In addition, when we performed the TR-FRET analysis based on AtKAI2-mEGFP and a negative control AtSMAX1 bearing StrepII-HiBiT tags in place of the 3×FLAG tag, no signal increase was observed (Figure S3A,B,C). Moreover, the signals gradually decreased upon titration of StrepII-HiBiT-AtSMAX1 to the pair of AtKAI2-mEGFP and 3×FLAG-AtSMAX1, strongly suggesting that the control AtSMAX1 competed with 3×FLAG-AtSMAX1 for binding to AtKAI2-mEGFP (Figure S3D). Taken together, we successfully established the TR-FRET assay system to specifically detect the agonist-dependent interaction between AtKAI2 and AtSMAX1.

**Figure 1.**
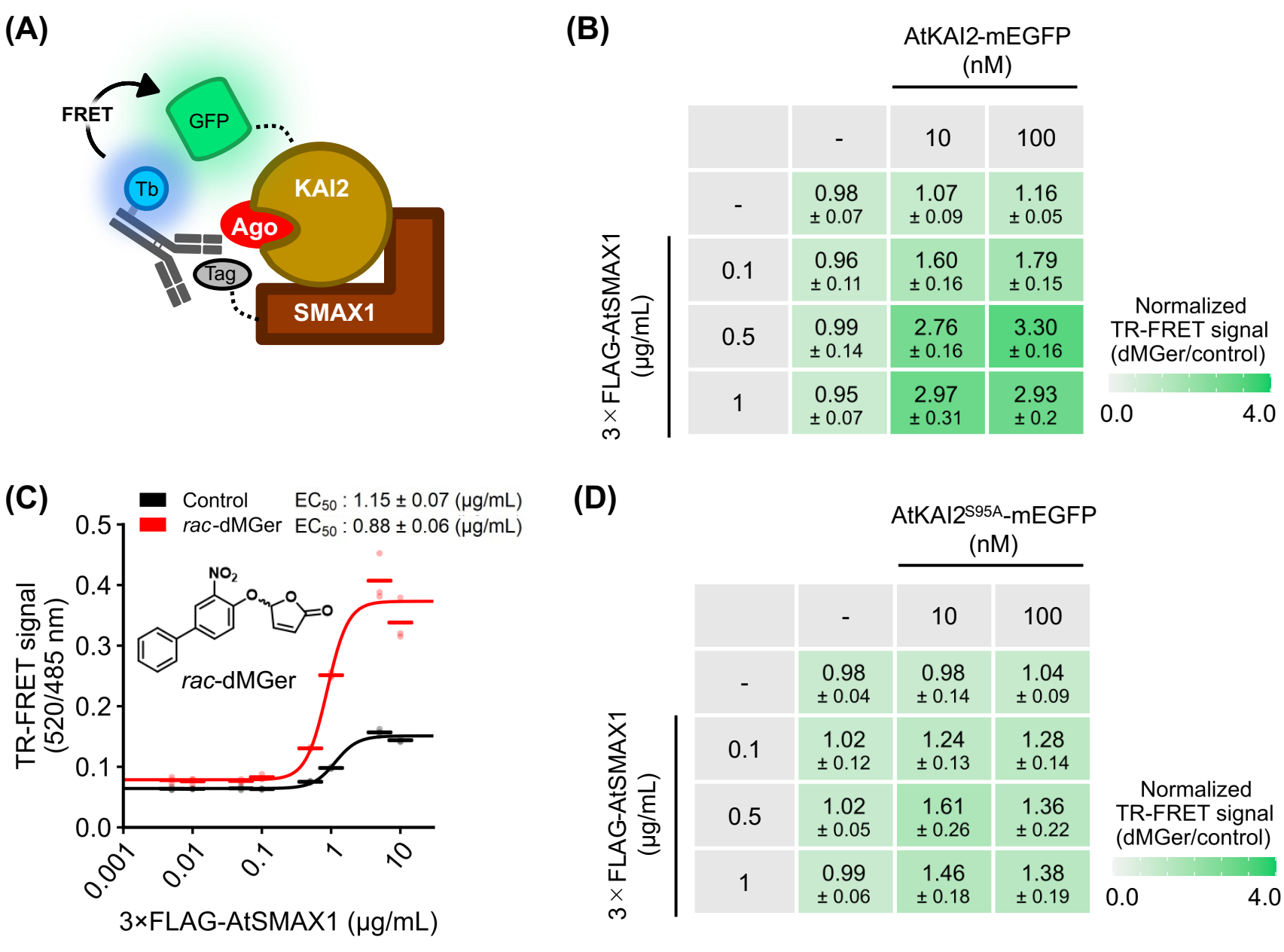
Development of the TR-FRET assay system for the interaction between Arabidopsis KAI2 and SMAX1. (A) Schematic of TR-FRET assay for measuring KAI2 agonist-induced PPIs. AtKAI2 is fused with mEGFP (GFP). AtSMAX1 is FLAG-tagged and labeled with an anti-FLAG antibody conjugated to terbium cryptate (Tb). KAI2 agonists induce signaling complex formation, resulting in an enhanced TR-FRET signal. (B) Dependence on KAI2 signaling components in AtKAI2–AtSMAX1 TR-FRET assays. Heatmap-projected values represent fold changes of TR-FRET signal upon treatment with *rac*-dMGer (5 μM) after a 180 min incubation period. Data are the means ± SD (*n* = 3). Values of TR-FRET signals before normalization are shown in Figure S2. (C) Dose-titration of AtSMAX1 in TR-FRET assays after a 180 min incubation period. Dots represent individual data values of three technical replicates. (D) Negative control of TR-FRET assays using the catalytic mutant protein, AtKAI2^S95A^-mEGFP. Heatmap-projected values represent fold changes of TR-FRET signal upon treatment with *rac*-dMGer (5 μM) after a 180 min incubation period. Data are the means ± SD (*n* = 3).

### Quantitative characterization of synthetic KAI2 agonists by TR-FRET assays

Although endogenous KL has not yet been identified, various synthetic butenolides have been reported as agonists for the KAI2 receptor. In particular, (–)-GR24 and dMGer have been commonly used as surrogate ligands for KL. We performed time-course titration experiments with dMGer, (–)-GR24, or Ger using TR-FRET measurements with the Arabidopsis KAI2–SMAX1 pair to quantitatively characterize each activity. Upon addition of various concentrations of *rac*-dMGer, TR-FRET signals gradually increased over time, as was the case with the SL receptors, AtD14 and OmKAI2d3 (Figure 2A,F) (Suzuki, Nishiyama, *et al*., 2025). Then, the half-maximal effective concentration (EC_50_) value was determined to be 11.8 nM by fitting the data obtained after a 180-min incubation. In addition to the racemic mixture, each enantiomer of dMGer, (+)-dMGer and (–)-dMGer, was evaluated. As a result, the EC_50_ values for (+)-dMGer and (–)-dMGer were calculated to be 6 and 267 nM, respectively (Figure 2B,C,F). The difference in EC_50_ values between the enantiomers was consistent with their reported bioactivities (Kushihara *et al*., 2025), strongly suggesting that our assay method can readily and quantitatively evaluate the agonistic activity of reported KAI2 agonists. In addition to dMGer, the titration experiments determined the EC_50_ values for (–)-GR24 and *rac*-Ger to be 6.2 and 1.41 μM, respectively (Figure 2D,E,F). The EC_50_ values obtained via TR-FRET showed that (+)-dMGer was more than 200-fold more potent than (–)-GR24 and *rac*-Ger. Previous studies have also demonstrated that dMGer is a superior agonist in Arabidopsis and rice (Okabe *et al*., 2023; Tanaka *et al*., 2026). Our TR-FRET assay strongly suggests that its potent PPI-inducing activity is likely one of the factors contributing to its potent *in vivo* activity. From a technical perspective, it is noteworthy that this method is capable of quantitatively evaluating ligand activity in the nanomolar range using only 20 μL of low-concentration protein samples.

**Figure 2.**
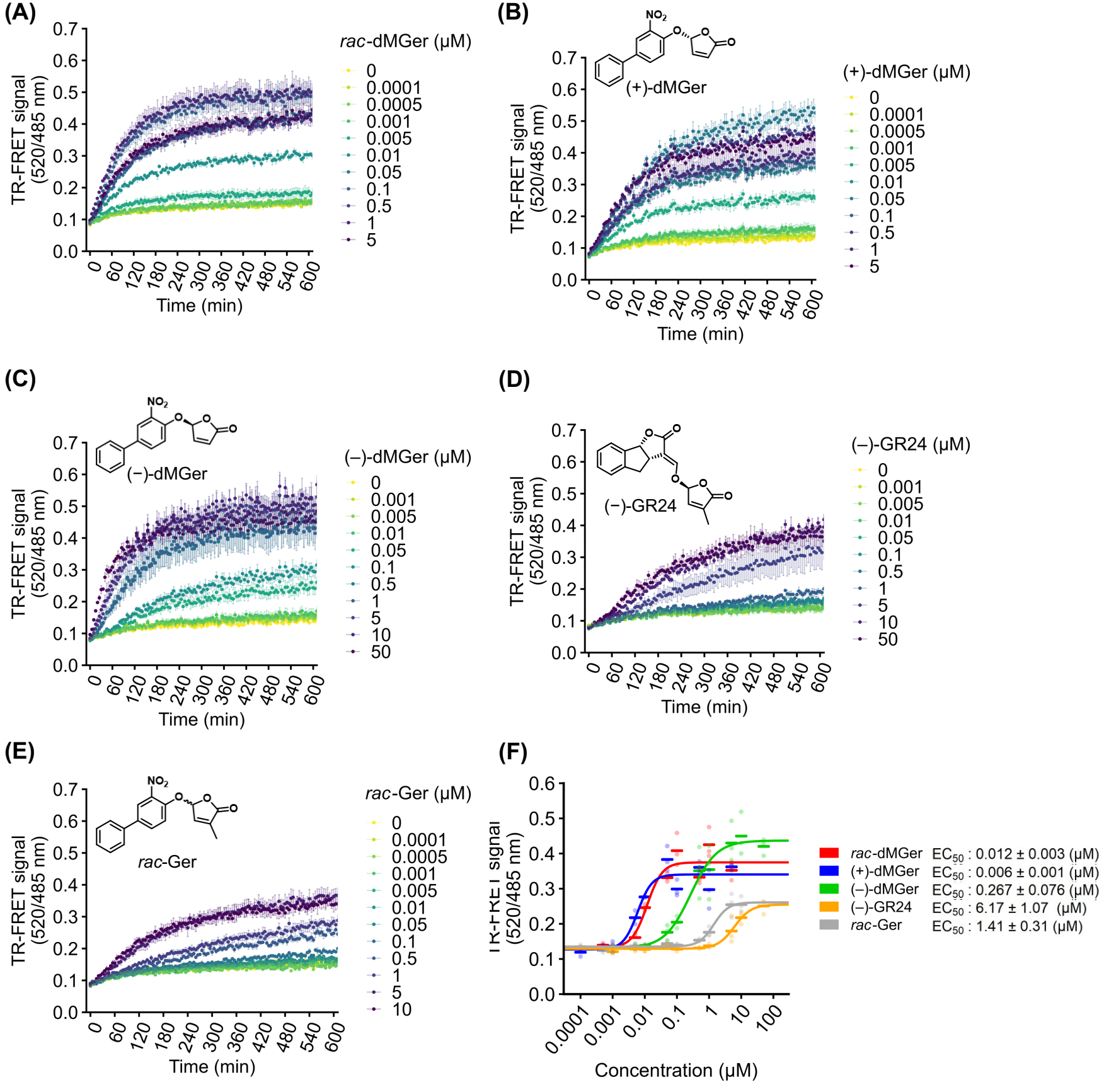
Quantitative and kinetic analysis of the activities of synthetic KAI2 agonists in TR-FRET assays. (A,C‒F) Kinetic measurements of AtKAI2–AtSMAX1 TR-FRET signals in the presence of the indicated concentrations of *rac*-dMGer (A), (+)-dMGer (C), (−)-dMGer (D), (−)-GR24 (E), and *rac*-Ger (F). The assays were performed using AtKAI2-mEGFP (10 nM) and 3×FLAG-AtSMAX1 (5 μg/mL). Data are the means ± SE (*n* = 3). (B) Dose-titration of *rac*-dMGer, (+)-dMGer, (−)-dMGer, (−)-GR24, and *rac*-Ger in AtKAI2–AtSMAX1 TR-FRET assays at a single time point (180 min) extracted from the data shown in Figure 2A,C‒F. Dots represent individual data values of three technical replicates.

### Quantitative characterization of karrikins by TR-FRET assays

As KARs stimulate seed germination through the *KAI2*–*MAX2*–*SMAX1/SMXL2* module, physical interactions between KAI2 receptors and KARs have been investigated. For instance, Guo *et al*. reported that karrikinolide-1 (KAR_1_) binds to AtKAI2, as examined by ^1^H-^15^N HSQC NMR, a KAR_1_-based fluorescence assay, and single-crystal X-ray crystallography (Guo *et al*., 2013). However, Waters *et al*. reported that neither KAR_1_ nor KAR_2_ affected the thermal stability of AtKAI2, as assessed by differential scanning fluorimetry (DSF), suggesting that the intact KARs are insufficient to activate AtKAI2 (Waters *et al*., 2015). Moreover, Khosla *et al*. reported that no KAI2 signaling complex formation was detected in Y2H assays even in the presence of KARs (Khosla *et al*., 2020). They proposed the possibility that KARs are converted into the true bioactive compounds *in planta* (Waters *et al*., 2015; Khosla *et al*., 2020; Sepulveda *et al*., 2022). Here, we further evaluated the agonistic activity of intact KAR_1_ and KAR_2_ by TR-FRET assays. Neither KAR substantially promoted the AtKAI2–AtSMAX1 interaction (Figure 3A,B,C). However, the TR-FRET signals slightly increased at the earliest time point upon addition of more than 50 μM KAR_1_, unlike the gradual signal increase observed for the above-tested agonists. Moreover, a similar KAR_1_-dependent response was also observed in the S95A mutant (Figure S4). These observations suggested that KAR_1_ unexpectedly interfered with the TR-FRET measurement at high concentrations. Taken together with previous reports indicating that KARs exhibit *in planta* activity at subnanomolar to nanomolar concentrations (Flematti *et al*., 2004; Nelson *et al*., 2009), our finding supports the hypothesis that unknown metabolic conversion of KARs is crucial for the strong activation of the KAI2 signaling pathway. Meanwhile, it cannot be ruled out that KARs allosterically activate KAI2 for the formation of a higher-order signaling complex with MAX2. These possibilities warrant further investigation.

**Figure 3.**
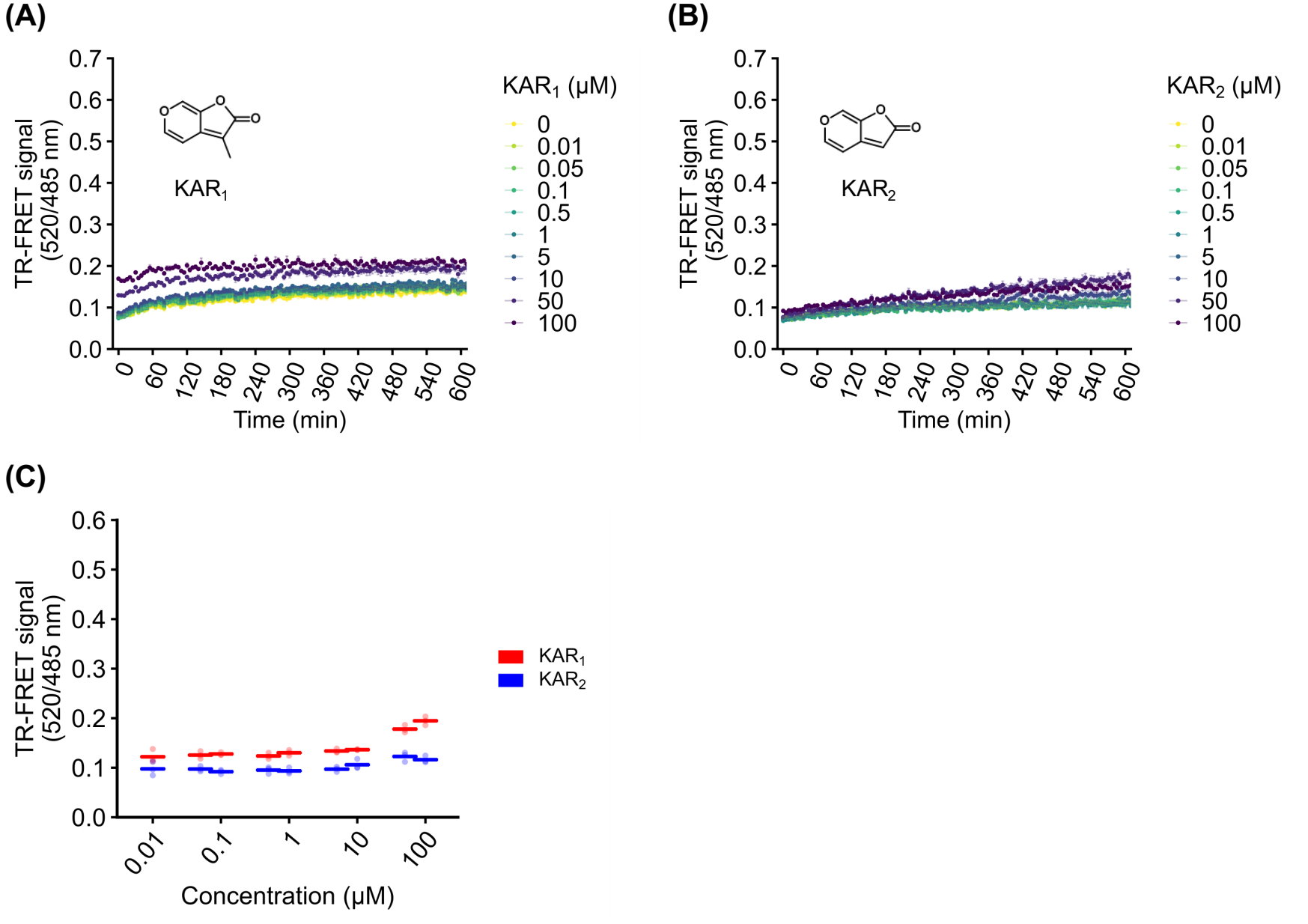
Quantitative and kinetic analysis of the KARs activities in TR-FRET assays. (A, B) Kinetic measurements of AtKAI2–AtSMAX1 TR-FRET signals in the presence of the indicated concentrations of KAR_1_ (A) and KAR_2_ (B). The assays were performed using AtKAI2-mEGFP (10 nM) and 3×FLAG-AtSMAX1 (1 μg/mL). Data are the means ± SE (*n* = 3). (B) Dose-titration of KARs in AtKAI2–AtSMAX1 TR-FRET assays at a single time point (180 min) extracted from the data shown in Figure 3A,B. Dots represent individual data values of three technical replicates.

### Quantitative characterization of sesquiterpene lactones by TR-FRET assays

Sesquiterpene lactones (STLs), specialized metabolites mainly found in Asteraceae plants, often serve as allelochemicals that regulate physiological responses such as phototropism (Yokotani-Tomita *et al*., 1997; Yokotani-Tomita *et al*., 1999) and germination (Joel *et al*., 2011; Raupp and Spring, 2013) of neighboring plants. In addition to KARs, some STLs have been proposed as candidate ligands for the KAI2 family proteins. Dehydrocostus lactone (DCL), one of the STLs produced and exuded by sunflower (*Helianthus annuus*), covalently binds to AtKAI2 as well as the SL receptor KAI2d of the root parasitic plant, *Orobanche cumana* (Han *et al*., 2024; Affholder *et al*., 2026; Shahul Hameed *et al*., 2026). In addition, several STLs, including costunolide, parthenolide, α-santonin, and alantolactone, interact with *Orobanche minor* KAI2d receptors, as evaluated by isothermal titration calorimetry and DSF assays (Takei *et al*., 2023). *In silico* docking simulations also suggested that other STLs, 8-epixanthatin (8EX) and tomentosin, can be accommodated within the catalytic pockets of the sunflower KAI2s, HaKAI2a and HaKAI2b (Rahimi and Bouwmeester, 2021). However, their agonistic/antagonistic activities for KAI2 have not been evaluated in detail. To address this issue, we quantitatively assessed the effects of commercially available STLs, DCL and 8EX, on the AtKAI2–AtSMAX1 interaction. Even at concentrations up to 50 μM, neither DCL nor 8EX raised the TR-FRET signals (Figure 4). These results indicated that these STLs have no agonistic activity against AtKAI2. Although some STLs contain α,β-unsaturated carbonyl groups that can potentially react with nucleophilic amino acid residues of KAI2 family proteins (Han *et al*., 2024; Affholder *et al*., 2026), such binding does not necessarily indicate receptor activation. Therefore, it is necessary not only to evaluate qualitative binding but also to determine quantitative agonistic activity. Our TR-FRET assay is able to evaluate the effects of unmetabolized compounds on the PPI induction activity, a key feature of agonist activity.

**Figure 4.**
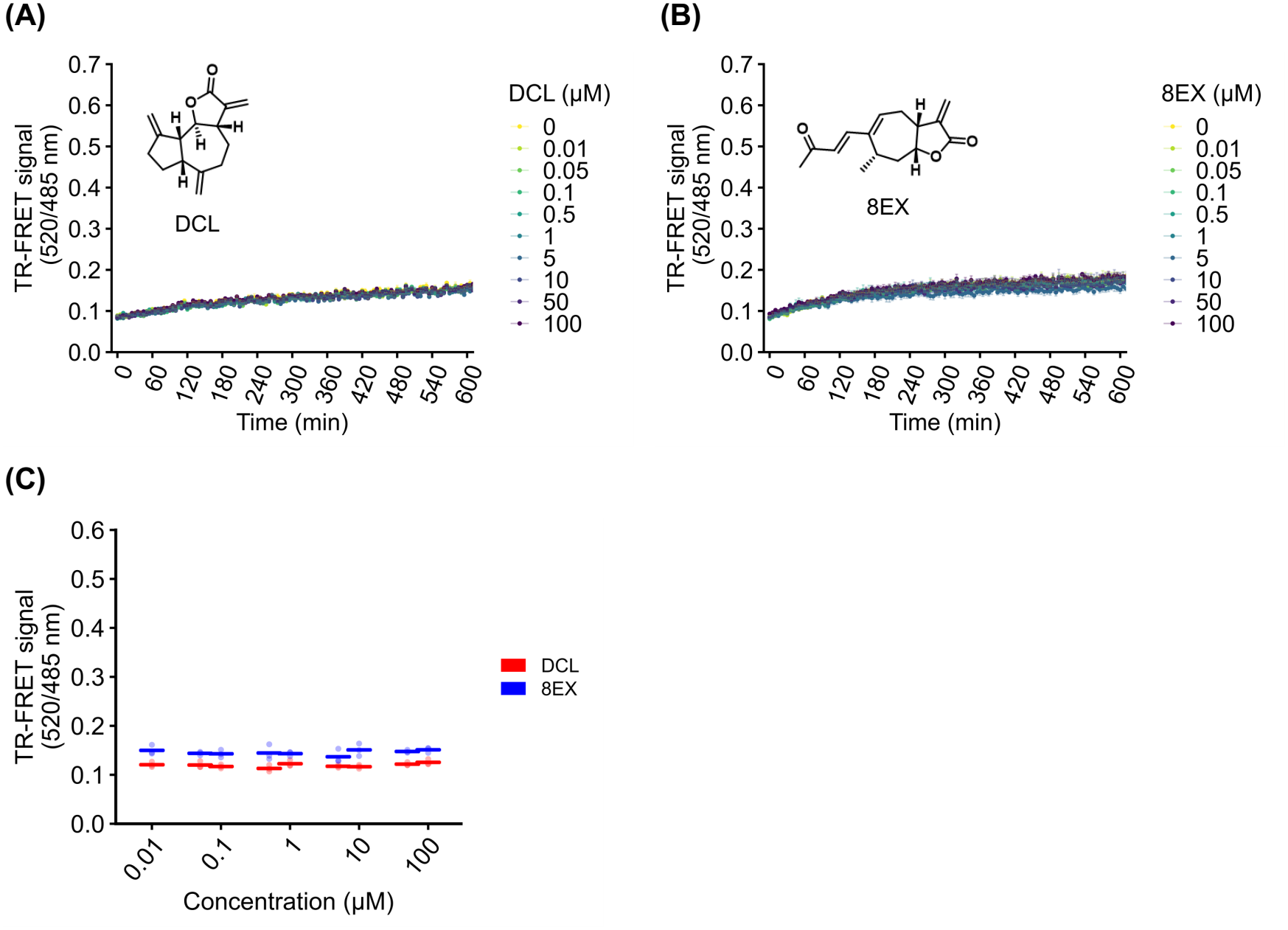
Quantitative and kinetic analysis of STL activities in TR-FRET assays. (A, B) Kinetic measurements of AtKAI2–AtSMAX1 TR-FRET signals in the presence of the indicated concentrations of DCL (A) and 8EX (B). The assays were performed using AtKAI2-mEGFP (10 nM) and 3×FLAG-AtSMAX1 (1 μg/mL). Data are the means ± SE (*n* = 3). (C) Dose-titration of agonists in AtKAI2–AtSMAX1 TR-FRET assays at a single time point (180 min) extracted from the data shown in Figure 4A,B. Dots represent individual data values of three technical replicates.

### Quantitative characterization of daidzin by TR-FRET assays

A recent report demonstrated that daidzin, a flavonoid produced by a rhizosphere bacterium, *Rhodanobacter* sp., acts as a ligand for KAI2, conferring drought tolerance to Arabidopsis (Sun *et al*., 2026). The direct interaction between daidzin and KAI2 was confirmed by microscale thermophoresis (MST) and DSF assays. Moreover, a Y2H assay revealed that daidzin induces the interaction between KAI2 and SMAX1. Given that daidzin is a glycoside, we hypothesized that its aglycone, daidzein, might display higher affinity for KAI2. We therefore evaluated the activity of daidzin and daidzein using our TR-FRET assay. Unexpectedly, neither daidzin nor daidzein induced the interaction between KAI2 and SMAX1 in the TR-FRET assay (Figure 5A,B,C). We therefore re-evaluated their activity using an Arabidopsis hypocotyl elongation assay. However, even in this assay, these compounds failed to exhibit the activity reported in a previous study (Figure 5D). We checked the purity of the compound used by HPLC and NMR and found no obvious impurities (Figure S5,S6). We also performed Y2H experiment but did not detect an enhancing effect of daidzin on the AtKAI2–AtSMAX1 interaction (Figure S7). Although further experiments are required, these results strongly suggest that daidzin and daidzein are unlikely to act as KAI2 ligands.

**Figure 5.**
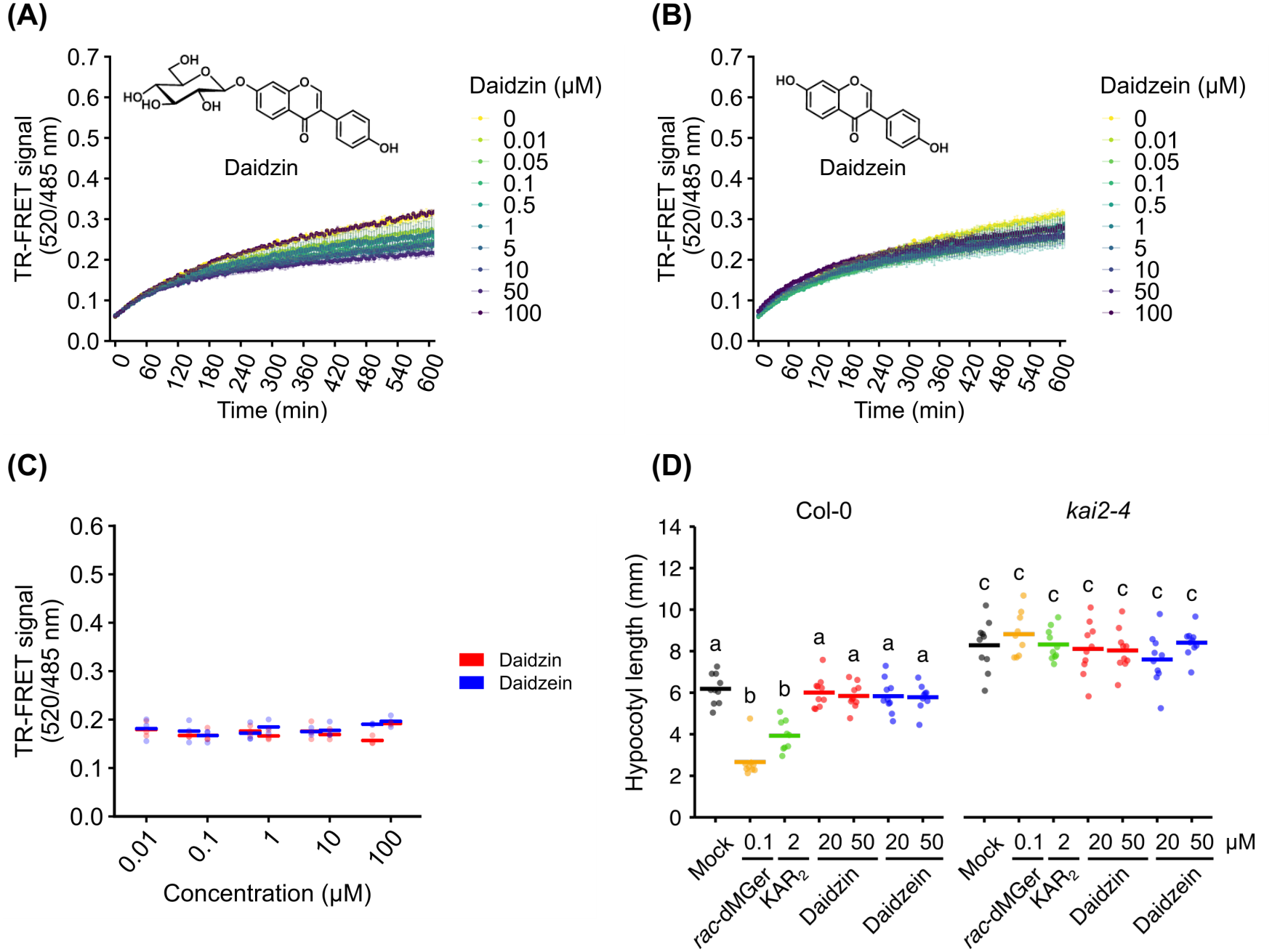
Quantitative and kinetic analysis of the agonistic activities of daidzin and daidzein TR-FRET signals in the presence of the indicated concentrations of daidzein (B). The assays were performed using AtKAI2-mEGFP (10 nM) and 3×FLAG-AtSMAX1 (1 μg/mL). Data are the means ± SE (*n* = 3). (C) Dose-titration of agonists in AtKAI2–AtSMAX1 TR-FRET assays at a single time point (180 min) extracted from the data shown in Figure 5A,B. Dots represent individual data values of three technical replicates. (D) Hypocotyl lengths of Arabidopsis seedlings treated with daidzin or daidzein for 3 days under continuous red light. Dots represent individual seedlings, and horizontal bars indicate means (*n* = 9-10). Different letters indicate significant differences determined by one-way ANOVA followed by Tukey’s HSD test (*P*<0.05).

## Discussion

Biochemical analyses are indispensable for quantifying the activity of unmetabolized candidate ligands. The convenient and robust TR-FRET platform developed in this study enables the sensitive and quantitative assessment of ligand activity. These advantages will facilitate the screening of natural and synthetic ligands as well as comprehensive structure-activity relationship studies. Although the hypothesis that STLs function as endogenous ligands or allelochemicals for KAI2 receptors has been discussed in several reports, direct biochemical evidence remains limited. In this study, neither DCL nor 8EX exhibited agonistic activity for Arabidopsis KAI2. Nevertheless, a wide range of STLs and their metabolites have been identified across diverse plant species (Agatha *et al*., 2024; Frey *et al*., 2024). Given both the structural diversity of STLs and the species-specific tuning of ligand recognition by KAI2 receptors, it remains possible that certain STLs are recognized by the KAI2 family proteins. Although daidzin was reported to act as a KAI2 ligand, we were unable to reproduce these findings. It might be possible that impurities contained in the reagent showed activity. Although further experiments are required to draw a definitive conclusion regarding the biological activity of this compound, it is most likely that daidzin or daizein are not the KAI2 ligands. Taken together, the TR-FRET system offers high sensitivity, enabling detection of natural agonists at pico- to nanogram levels while being resilient to interference from impurities (Suzuki, Nishiyama, *et al*., 2025). Therefore, we believe that this TR-FRET method is a valuable tool for the future discovery and characterization of KAI2 ligands.

The KAI2 signaling pathway is mediated through a series of molecular events involving receptor activation, assembly of the E3 ubiquitin ligase machinery, degradation of transcriptional repressors, and ligand hydrolysis. This complexity makes it difficult to fully understand the molecular mechanism. Recent X-ray crystallographic and cryogenic electron microscopy (Cryo-EM) analyses of the complex between MAX2 and D14/KAI2d suggest that these receptors undergo dynamic structural changes during interaction with MAX2 (Yao *et al*., 2016; Liu *et al*., 2023; Vancea *et al*., 2025). Furthermore, Cryo-EM data revealed various phases of the ternary complex structure comprising KAI2d, MAX2 and SMAX1, suggesting that the position of SMAX1, the ubiquitinated substrate, is dynamically regulated during the ubiquitination process. Building on these pioneering structural studies, future analyses with higher temporal resolution would lead to a more detailed understanding of these molecular mechanisms. Because TR-FRET is an excellent analytical method for studying the kinetics of intermolecular interactions, we believe that this technique can provide insights into the temporal process underlying KAI2 signaling. Moreover, although KL has not been identified, previous findings suggest that the KAI2-mediated hydrolysis of agonists is related to signal induction (Waters *et al*., 2015; Kushihara *et al*., 2025). Our TR-FRET-based analyses are therefore expected to help clarify the causal relationship between ligand hydrolysis and PPI dynamics.

## Materials and Methods

### Chemicals

Dehydrocostuslactone, daidzin, and daidzein for TR-FRET assays were purchased from Tokyo Chemical Industry Co., Ltd. (Tokyo, Japan). Daidzin and daidzein for Arabidopsis hypocotyl assays were also purchased from FUJIFILM Wako Pure Chemical Corp. (Osaka, Japan) and Angene International Limited Co.,Ltd. (Nanjing, China), and the chemical consistency across different suppliers were confirmed by HPLC and LC-MS/MS analyses (Figure S5,S6). 8-Epixanthatin was purchased from MedChemExpress LLC (New Jersey, USA). KAR_1_ and KAR_2_ were purchased from Cayman Chemical (Michigan, USA) and Toronto Research Chemicals (Ontario, Canada), respectively. dMGer, Ger, and (−)-GR24 were prepared as described in previous papers (Okabe *et al*., 2023; Kushihara *et al*., 2025; Fukui *et al*., 2019; Suzuki, Nishiyama, *et al*., 2025).

### Vector construction

Following the procedure described in the previous study, the protein expression vectors for mEGFP-fused AtKAI2/AtKAI2^S95A^ and 3×FLAG/StrepⅡ-HiBiT-tagged AtSMAX1 were prepared by using pET47b-6×HN and pET26b-based vectors, respectively (Suzuki, Nishiyama, *et al*., 2025). DNA oligonucleotides used in this study are listed in Table S1.

### Protein expression and purification

AtKAI2 proteins fused to mEGFP were purified as previously described and stored at –80°C until use (Suzuki, Nishiyama, *et al*., 2025). The expression and purification of AtSMAX1 protein were performed according to the previous study with slight modifications (Khosla *et al*., 2020; Suzuki, Nishiyama, *et al*., 2025). After induction of protein expression, the *E. coli* cells were harvested by centrifugation at 3,500 × g and the pellet was stored at −30°C until use. The pellet was resuspended in lysis buffer [50 mM sodium phosphate buffer (pH 7.6), 300 mM NaCl, 5 mM imidazole, 1×EDTA-free protease inhibitor cocktail (nacali tesque), 1.0 mg/mL Lysozyme, 0.1% Tween 20, with or without 10 units/mL Benzonase (Merck)] and incubated for 30–60 min on ice. The resuspended cells were lysed with gentle sonication. After centrifugation at 18,000 × g for 30 min, the supernatant was subjected to affinity chromatography using nickel sepharose resin. The column was washed with the washing buffer [50 mM sodium phosphate buffer (pH 7.6), 300 mM NaCl, 20 mM imidazole]. The bound protein was eluted with the elution buffer [50 mM sodium phosphate buffer (pH 7.6), 300 mM NaCl, 250 mM imidazole]. The eluate was concentrated using VIVASPIN Turvo15 (Sartorius) and buffer-exchanged into 1× PBS (–). The AtSMAX1 protein solution was aliquoted into appropriate volumes, immediately frozen in liquid nitrogen, and stored at −80°C until use. The 3×FLAG/StrepⅡ-HiBiT-tagged AtSMAX1 proteins were characterized by SDS-PAGE analyses with Coomassie Brilliant Blue (CBB) staining and Western/HiBiT blotting analyses with anti-DDDDK (FLAG)-tag monoclonal antibody-HRP conjugate (Medical & Biological Laboratories) or Nano-Glo HiBiT Blotting System (Promega) according to the same procedure described in the previous paper (Suzuki, Nishiyama, *et al*., 2025).

### *In vitro* Pull-down assay

AtKAI2-mEGFP (6.3 μg) was immobilized on 10 μL of GFP-Trap Magnetic Particles M-270 (Proteintech) at 4°C for 1 h with agitation. The beads were washed with 500 μL of washing buffer [50 mM HEPES-KOH (pH7.0), 150 mM NaCl, 0.1 mg/mL BSA, 10% glycerol, 0.1% Tween 20] three times. 3×FLAG-AtSMAX1 protein (0.2 μg) was added to the beads in 40 μL of assay buffer [50 mM HEPES-KOH (pH7.0), 150 mM NaCl, 0.1 mg/mL BSA, 10% glycerol, 2 mM sodium L-ascorbate, 1% DMSO, 0.1% Tween 20] with or without 50 μM *rac*-dMGer. After incubation at 4°C for 30 min with agitation, the beads were washed with 200 μL of washing buffer five times. Bound proteins were extracted with 20 μL of 1×SDS-PAGE sample buffer by boiling. The samples were subjected to SDS-PAGE and western blotting analysis according to the same procedure described in the previous paper (Suzuki, Nishiyama, *et al*., 2025).

### TR-FRET assay

For the TR-FRET analyses, the samples were prepared as described in the previous study with slight modifications (Suzuki, Nishiyama, *et al*., 2025). The experiments were performed in reaction buffer [50 mM HEPES-KOH (pH7.0), 150 mM NaCl, 2 mM sodium L-ascorbate, 0.1 mg/mL BSA, 1× HTRF mAb anti-FLAG Tb-Conjugate (Revvity)] with the indicated concentrations of proteins, chemicals and solvents (acetone or DMSO). Unless otherwise stated, the final concentration of acetone was adjusted to 1% (v/v). Measurements were taken on a microplate reader Infinite 200 PRO F Plex (TECAN) with the following settings (mEGFP: excitation 340(35)nm, emission A 520(10)nm, emission B 485(20)nm, 120 μs delay time, 200 μs integration time, 5 min intervals). The TR-FRET signal was taken as the emission A/emission B intensity ratio.

### Chemical analysis

HPLC analyses were performed using a Waters Alliance e2695 Separations Module equipped with a 2998 photodiode array (PDA) detector. Compounds were separated with an Atlantis T3 Column (5 μm, φ 4.6×100 mm; Waters) maintained at 35 °C, using the mobile phases (A) H_2_O with 0.1% (v/v) acetic acid; and (B) MeOH with 0.1% (v/v) acetic acid, at a flow rate of 1.2 mL/min. The following gradient program was used: 0-1 min, isocratic at 20% B; 1-15 min, a linear gradient from 20% to 100% B; 15-20 min, 100%B; and 20-30 min, re-equilibration at 20%B. Data were acquired and processed using the software Empower 3 (Waters, USA). LC-MS/MS analyses were performed using a SCIEX 4000 QTRAP mass spectrometer coupled to an ExionLC AD UHPLC system. Compounds were separated with a CORTECS UPLC C18+ column (1.6 μm, 2.1×100 mm) maintained at 35 °C, using the mobile phases (A) H_2_O with 0.05% (v/v) acetic acid; and (B) MeCN with 0.05% (v/v) acetic acid, at a flow rate of 0.3 mL/min. The following gradient program was used: 0-1 min, isocratic at 5% B; 1-8 min, a linear gradient from 5% to 60% B; 8-10 min, isocratic 98%B; and 10-12.5 min, re-equilibration at 5%B. Mass spectrometry was performed in negative electrospray ionization (ESI) mode with the following parameters for daidzin and daidzein, respectively: CE, −60/−45 eV; DP, −50/−120 V; EP, −10 V; CXP, −15 V; CUR, 10; CAD, high; IS, −4500 V; TEM, 500 °C; GS1, 40/60; and GS2, 80. Enhanced product ion (EPI) spectra were acquired using precursor ions at *m*/*z* 415.1 for daidzin and *m*/*z* 253.0 for daidzein, with a scan rate at 4000 Da/s, a fixed LIT fill time at 20 ms and Q0 trapping enabled. Data were acquired and processed using the software Analyst 1.6.3 (SCIEX). ^1^H-NMR spectra were recorded on a JNM–ECS–400 spectrometers (JEOL, Tokyo, Japan) in DMSO-*d_6_* using tetramethylsilane (TMS) as an internal standard.

### Arabidopsis hypocotyl elongation assay

For Arabidopsis hypocotyl elongation assays, the ecotype Columbia-0 (Col-0) was used as wild-type. *kai2-4* was originally in the Landsberg *erecta* (Ler) background and subsequently backcrossed into the Col-0 background (Umehara *et al*., 2015). Seeds were surface-sterilized and stratified by soaking in a sterilizing solution [¼-strength Murashige and Skoog (MS) salts, 2% (v/v) Plant Preservative Mixture (PPM; Plant Cell Technology, Inc., USA), and 0.005% (v/v) Triton X-100] for 4 days at 4 °C in the dark. After washing three times with sterile water, seeds were suspended in 0.1% (w/v) agar and sown onto half-strength MS medium with MS vitamins, 1% (w/v) sucrose, and 1% (w/v) agar. Seedlings were grown vertically at 22 °C under long-day white light conditions (16 h light/8 h dark) for 3 days. Seedlings showing similar growth were then transferred to fresh half-strength MS medium supplemented with the indicated chemicals and grown vertically at 22 °C under continuous red light (630 nm, approximately 35 μmol m⁻² s⁻¹) for another 3 days. The final concentration of the solvent (DMSO) was adjusted to 0.5% (v/v) in the medium. Hypocotyl lengths were measured from photographs using Fiji. Seedlings with impaired root elongation were presumed to be injured during transfer and excluded from the analysis.

### Yeast-two hybrid assay

Y2H vectors (KAI2-pGADT7 and SMAX1-pGBKT7) were prepared in our previous study (Okabe *et al*., 2023). These vectors were co-transformed with the yeast strainY2H Gold (Clontech) and the transformants were grown on SD/-Trp/-Leu for 2 days at 30 °C. Interactions between the two proteins were examined on SD/-Trp/-Leu/-His/-Ade containing a 200 times dilution of the tested chemicals in DMSO (0.5% DMSO was used as a control). The plates were kept for 3 days at 30 °C.

## Data analysis and graphics

For the calculations of EC_50_ values, the plots were fitted using a four-parameter logistic model using the R drc package (Ritz *et al*., 2015). Graphs were drawn using the R ggplot2 package (Wickham, 2016).

## Author contributions

Y.H. performed the majority of the experiments in this study with guidance from K.N. and Y.S.; T.S. performed part of the plasmid and protein preparation; J.T. synthesized (+)- and (–)-dMGer; R.S., K.H., and K.M. performed the chemical analyses of the purchased reagents and the hypocotyl elongation assay with guidance from S.Y.; K.A. performed the Y2H assay; K.N. and Y.S. designed the research. All authors wrote the manuscript.

## Funding

JST ACT-X (JPMJAX22BH to K.N.), Hamamatsu Foundation for Science and Technology Promotion (to K.N.), JSPS KAKENHI (19K05852, 22H02276, 23H05409 and 24H00878 to Y.S.), JST FOREST Program (JPMJFR211S to Y.S.).

## Conflict of Interest Statement

The authors have no conflicts of interest to declare.

## Short legends for Supporting Information

Figure S1. Preparation of the FLAG-tagged AtSMAX1 recombinant protein.

Figure S2. Values of TR-FRET signals with AtKAI2–AtSMAX1 before normalization.

Figure S3. Negative control of TR-FRET assays using FLAG-tag-free AtSMAX1.

Figure S4. Changes TR-FRET signals in the AtKAI2S95A–AtSMAX1 pair upon titration of KAR1.

Figure S5. Chemical analysis of daidzin from different suppliers.

Figure S6. Chemical analysis of daidzein from different suppliers.

Figure S7. Analysis of the AtKAI2–AtSMAX1 interaction by Y2H.

Table S1. Primers used in this study.

## Notes

### Competing Interest Statement

The authors have declared no competing interest.

