## Supplementary Information for "*In vitro* Time-resolved FRET-based Quantitative Profiling of Candidate KAI2 Ligands"

**Title**

**Figure S1. Preparation of the FLAG-tagged AtSMAX1 recombinant protein.**

**Figure S2. Values of TR-FRET signals with AtKAI2–AtSMAX1 before normalization.**

**Figure S3. Negative control of TR-FRET assays using FLAG-tag-free AtSMAX1.**

**Figure S4. Changes TR-FRET signals in the AtKAI2^S95A^–AtSMAX1 pair upon titration of KAR_1_.**

**Figure S5. Chemical analysis of daidzin from different suppliers.**

**Figure S6. Chemical analysis of daidzein from different suppliers.**

**Figure S7. Analysis of the AtKAI2–AtSMAX1 interaction by Y2H.**

**Table S1. Primers used in this study.**

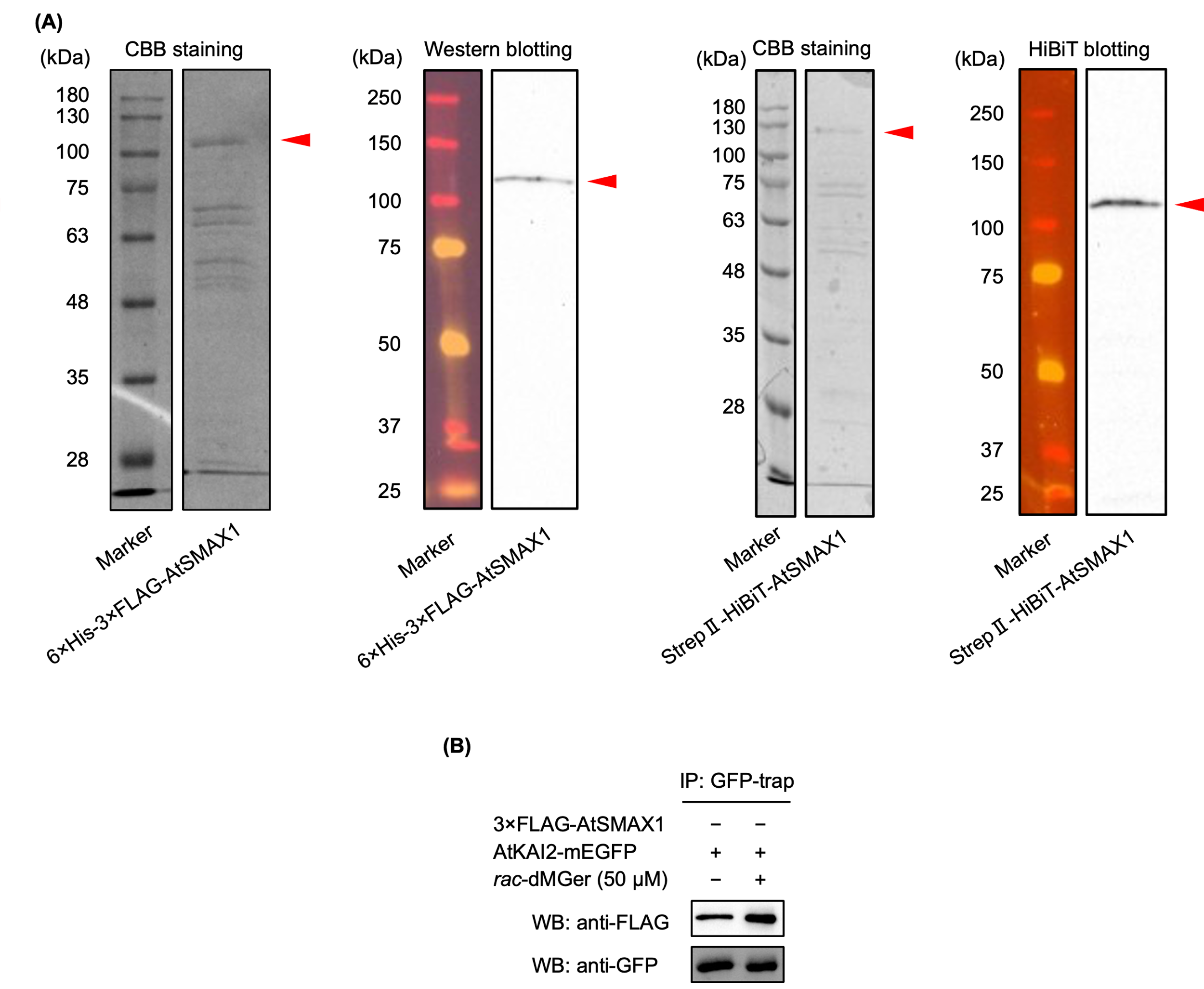

Figure S1. Preparation of the FLAG-tagged AtSMAX1 recombinant protein. (A) SDS-PAGE analyses with Coomassie Brilliant Blue (CBB) staining and Western/HiBiT blotting analyses for AtSMAX1 proteins after purification. The red arrows indicate the gel bands corresponding to the size of AtSMAX1. (B) Pull-down assay to detect *rac*-dMGer-induced complex formation of AtKAI2–AtSMAX1 pair. AtKAI2-mEGFP was detected by the anti-GFP antibody. AtSMAX1 was detected by the anti-FLAG antibody. IP, immunoprecipitation. WB, western blotting.

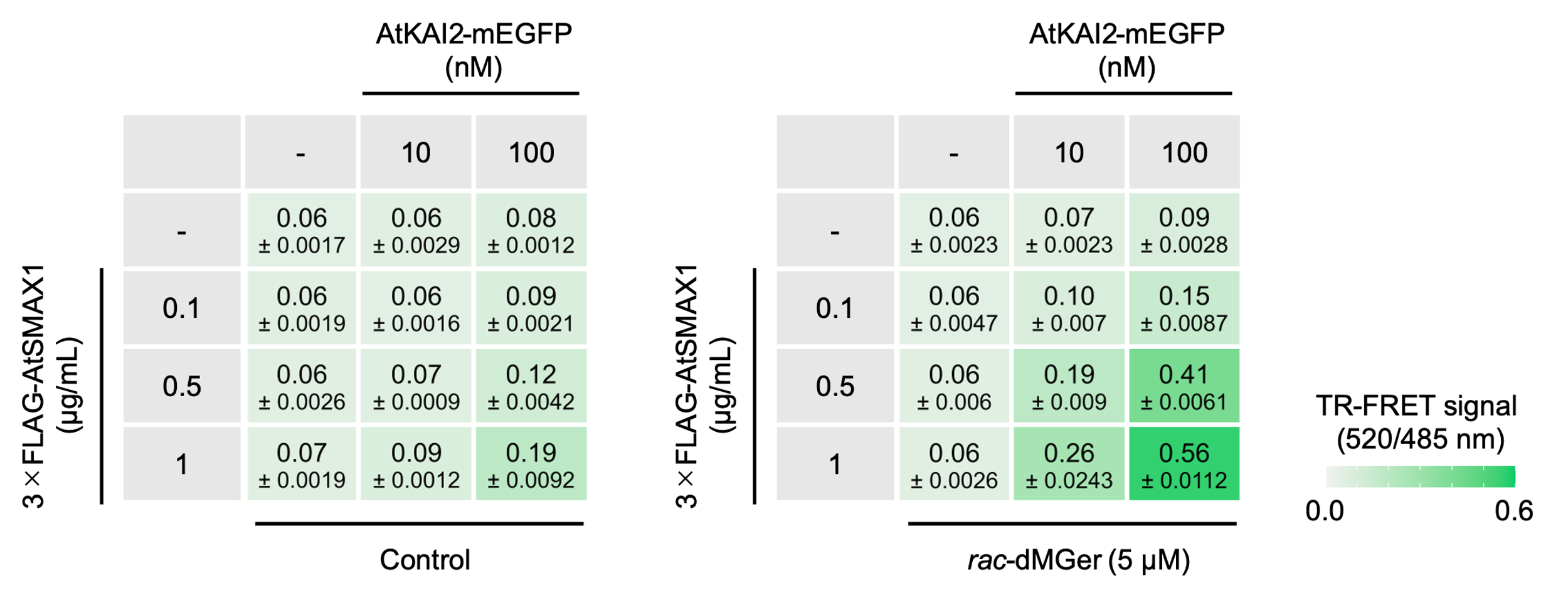

Figure S2. Values of TR-FRET signals with AtKAI2–AtSMAX1 in the absence (A) or presence of 5 μM *rac*-dMGer (B) at a 180 min incubation period. Data are the means ± SD (*n =* 3). The normalized TR-FRET signals based on these data are shown Figure 1B.

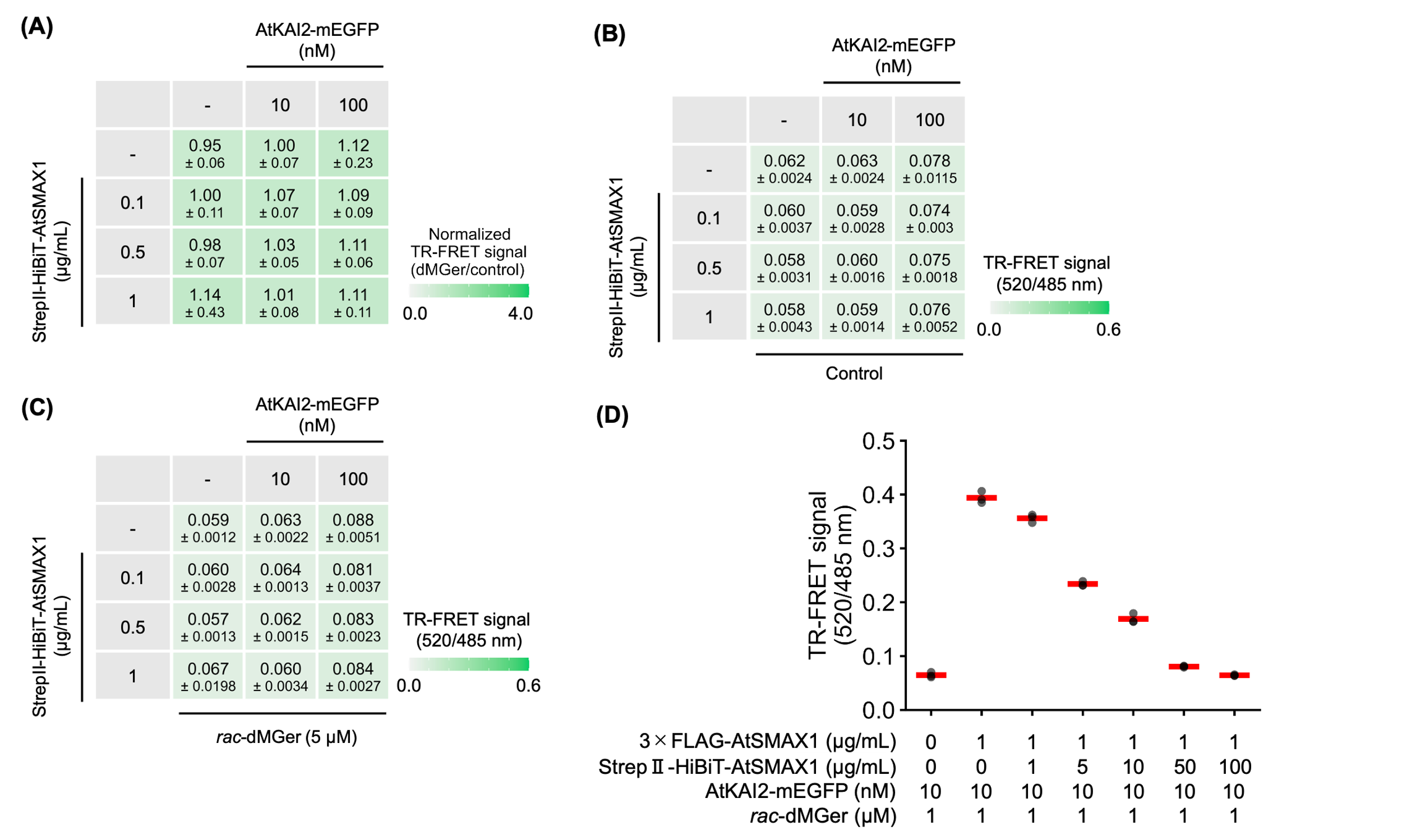

Figure S3. Negative control of TR-FRET assays using the FLAG-tag-free AtSMAX1 proteins. (A) SDS-PAGE analysis with CBB staining and HiBiT blotting using Nano-Gro HiBiT Blotting system (Promega) of StrepⅡ-HiBiT-AtSMAX1 protein after purification. The red arrows indicate the gel bands corresponding to the size of each recombinant protein. (B) TR-FRET assay using StrepⅡ-HiBiT-AtSMAX1 in the presence of Tb-cryptate-modified anti-FLAG antibody. Heatmap-projected values represent fold changes of TR-FRET signal (means ± SD) upon treatment with 5 μM *rac*-dMGer at a 180 min incubation period. Values of TR-FRET signals before normalization are shown in (C) and (D). (E) Anti-FLAG-based TR-FRET competition assay between 3×FLAG-AtSMAX1 and StrepⅡ-HiBiT-AtSMAX1 in the presence of 1 μM *rac*-dMGer. (C,D,E) Data are the means ± SE (*n =* 3) at a 180 min incubation period. Dots represent individual data values of three technical replicate.

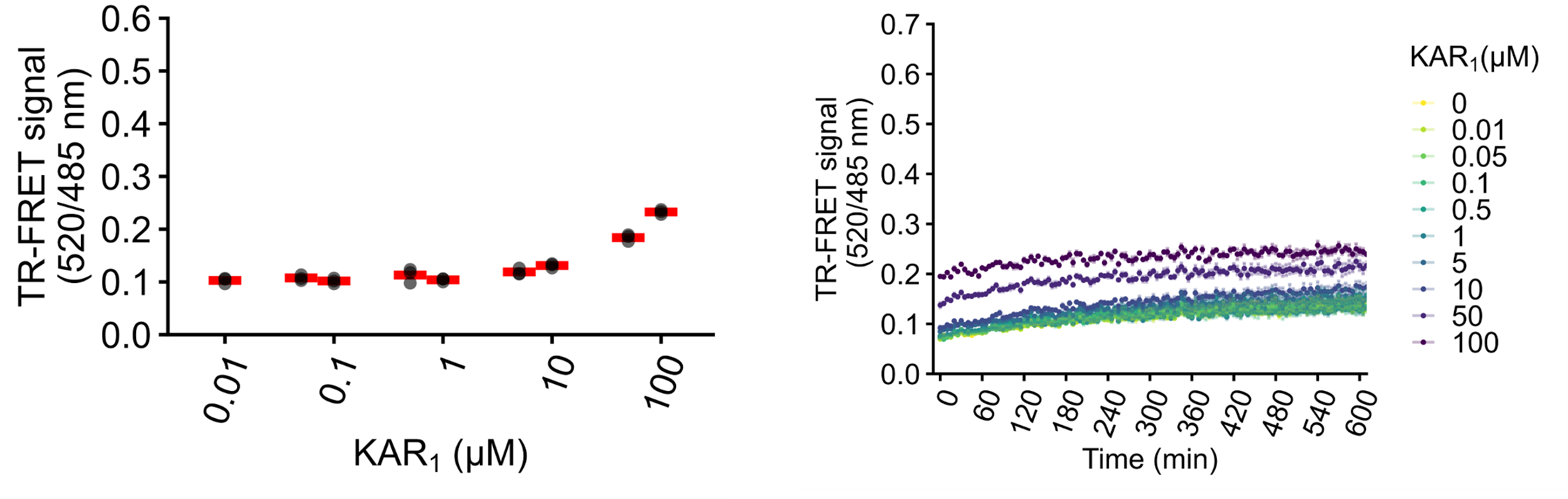

Figure S4. Changes of TR-FRET signals in the AtKAI2^S95A^–AtSMAX1 pair upon titration of KAR_1_. (A) Time-course TR-FRET assays performed using AtKAI2^S95A^-mEGFP (10 nM) and 3×FLAG-AtSMAX1 (1 μg/mL) in the presence of the indicated concentrations of KAR_1_. (B) The dose-dependent TR-FRET signals at a single time point (180 min) extracted from the data shown in (A). Data are the means ± SE (*n =* 3). Dots represent individual data values of three technical replicates.

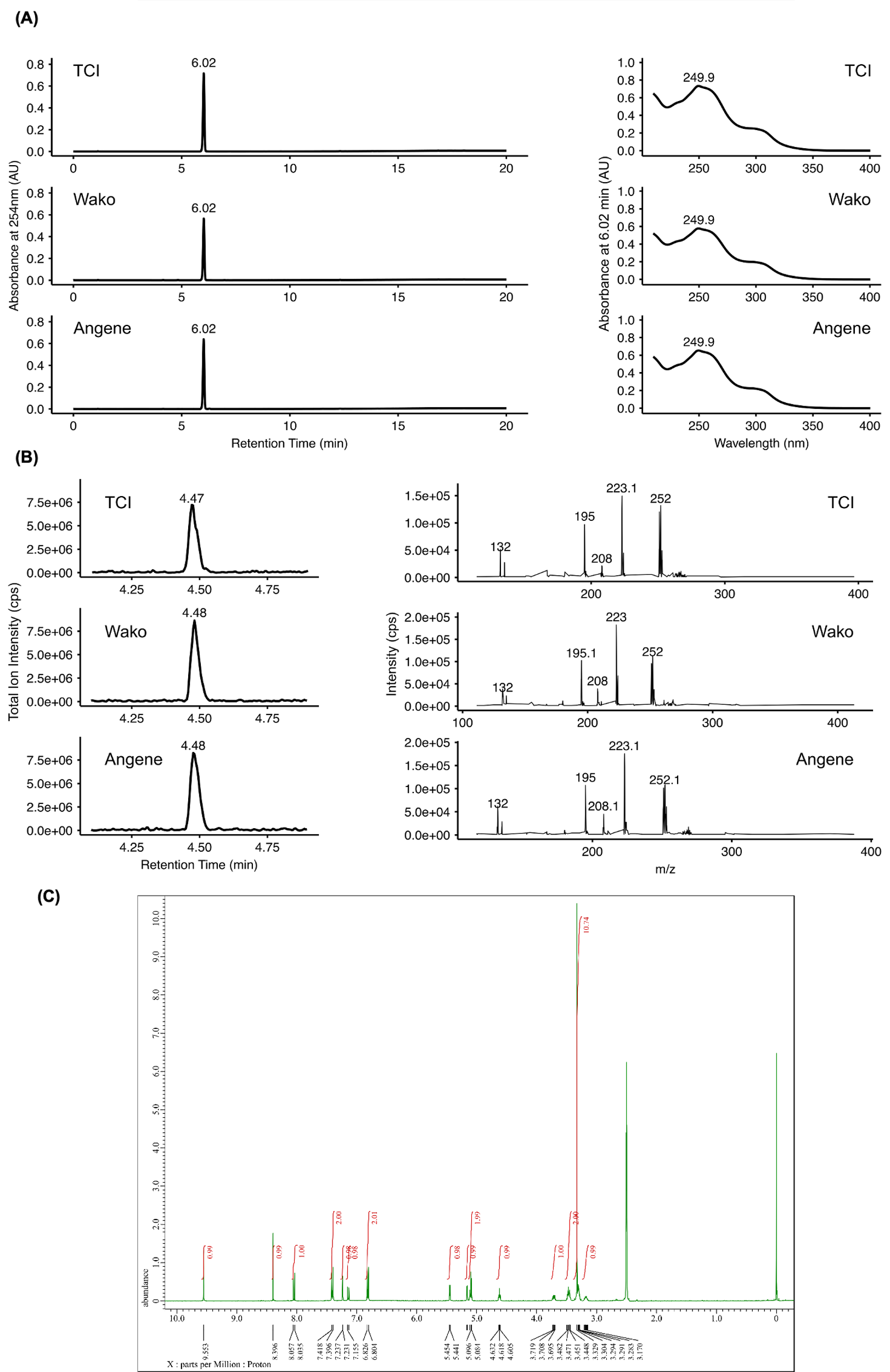

Figure S5. Chemical analysis of daidzin from different suppliers. (A) HPLC chromatogram at 254 nm and UV absorption spectra correponding to the major peak (RT = 6.02 min). (B) LC-MS/MS, showing the total ion chromatogram and mass spectra of the major peak from enhanced product ion (EPI) scan mode. (C) ^1^H-NMR spectrum of daidzin from Angene.

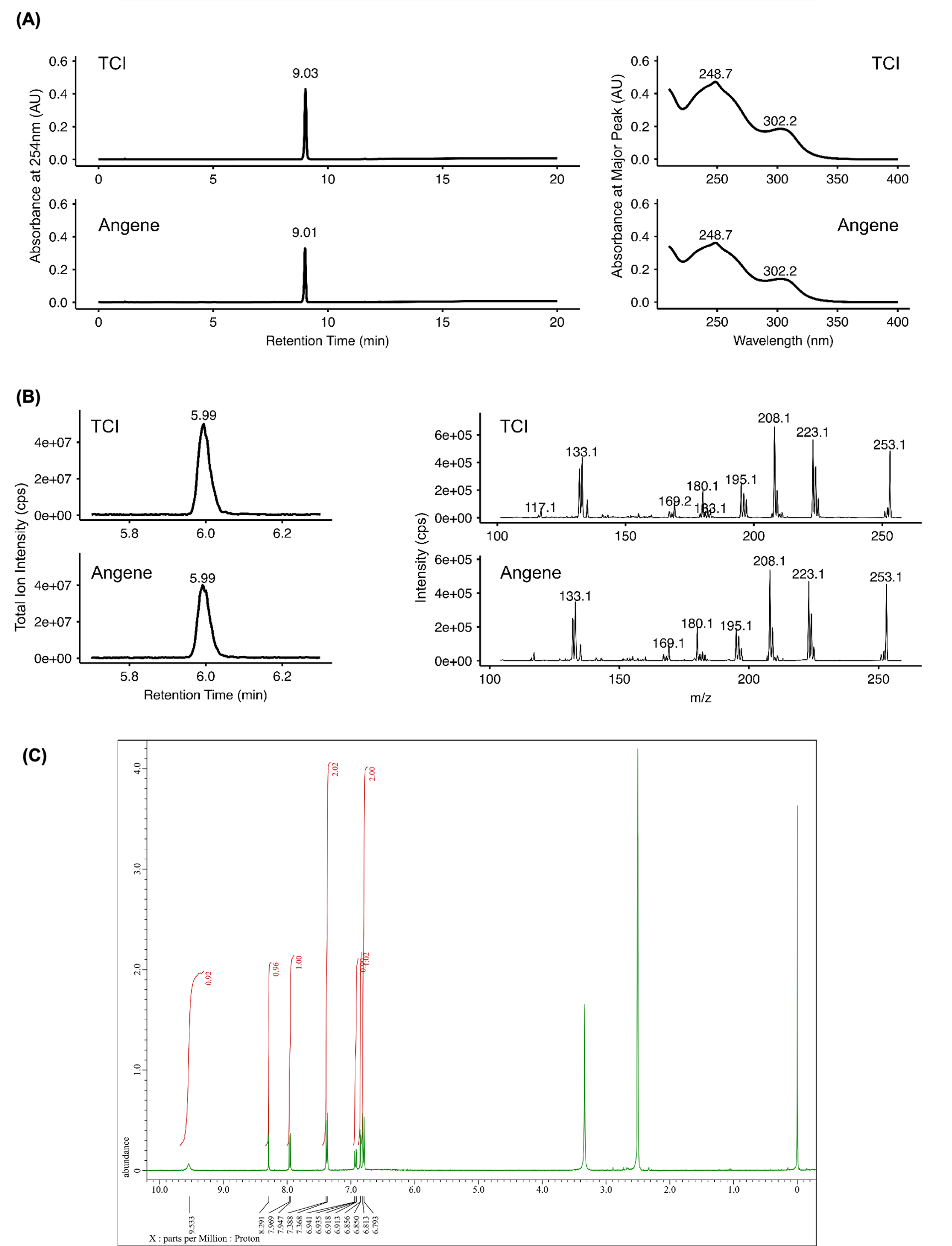

Figure S6. Chemical analysis of daidzein from different suppliers. (A) HPLC chromatogram at 254 nm and UV absorption spectra corresponding to the major peak (RT = 9.02 min). (B) LC-MS/MS, showing the total ion chromatogram and mass spectra of the major peak from enhanced product ion (EPI) scan mode. (C) ^1^H-NMR spectrum of daidzein from Angene.

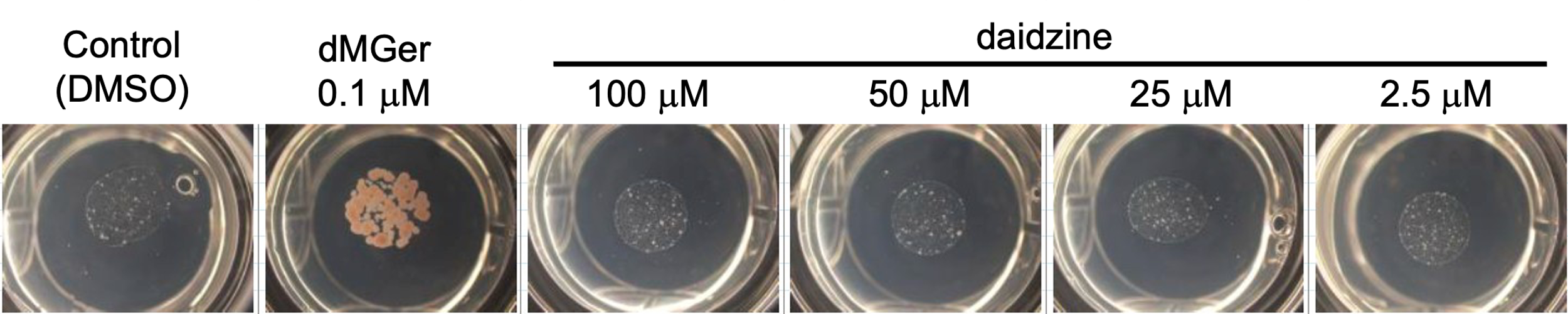

Figure S7. Analysis of the AtKAI2–AtSMAX1 interaction by Y2H. Yeast transformants were spotted onto the selective medium (SD/−Leu/−Trp/−His/-Ade) in the absence or presence of dMGer or daidzine at indicated concentrations.

**Table S1. Primers used in this study.**

| Name | Sequence |  |
| --- | --- | --- |
| AtKAI2_pET_6×HN_C-mEGFP-IF-F | CCTCTTTCAGGGACCCGGG ATGGGTGTGGTAGAAGAAGCTCAC | Construction of pET47b-6×HN-AtKAI2/AtKAI2^S95A^-mEGFP |
| AtKAI2_pET_6×HN_C-mEGFP-IF-R | GGCACCAGAGCGAGCTCCATAGCAATGTCATTACGAATGTGACGG | Construction of pET47b-6×HN-AtKAI2/AtKAI2^S95A^-mEGFP |
| AtSMAX1_pET26_3×FLAG _IF_F | ACGATGACAAGGATCCGATGAGAGCTGGTTTAAGTACGATTCAACAG | Construction of pET26b-3×FLAG-AtSMAX1 |
| AtSMAX_pET26_3×FLAG _IF_R | TGGTGGTGGTGGTGCTCGAGTACTGCCAAAGTAATAGTTGTCGGCAG | Construction of pET26b-3×FLAG/StrepⅡ-HiBiT-AtSMAX1 |
| AtSMAX1_pET26b_HiBitStrep_IF_F | CGGTAGCTCAGGATCCATGAGAGCTGGTTTAAGTACGATTCAACAG | Construction of pET26b-StrepⅡ-HiBiT-AtSMAX1 |
